# Interfacial structure of silicone-encapsulated CMOS ICs for implantable neurotechnology

**DOI:** 10.64898/2026.12.18.775273

**Authors:** Ahmad Shah Idil, Anne Vanhoestenberghe, Nicholas de Neufville Donaldson

## Abstract

**Objective:** Silicone rubber protects implanted electronics even though it is permeable to water vapour, because it remains bonded to the substrate. The structure of the silicone next to the bonded interface has not been examined after long-term ageing. We report a cross-section of a silicone– silicon nitride interface after 300 days of accelerated ageing.

**Approach:** An aluminium interdigitated comb on 1 µm of plasma-enhanced chemical vapour deposited silicon nitride, encapsulated in MED-6015 silicone after air-plasma activation, was aged in phosphate-buffered saline at 67 °C alongside the cohort reported in a companion paper. It was then cross-sectioned with a low-energy argon-plasma process and imaged by scanning electron microscopy, before and after a chromium coating. A periodic pattern on the silicone section face was measured by Fourier analysis.

**Main results:** The silicone remained in continuous contact with the metallisation and the passivation, with no delamination, voids or corrosion. The silicone section face carried a periodic pattern of bands, already present before coating, whose period was 0.8–1.0 µm everywhere, but whose orientation depended on position: near the substrate the bands ran perpendicular to the interface, whereas further into the bulk they formed labyrinthine patterns and domains of orthogonal orientation.

**Significance:** Whether the pattern is wrinkling of a surface layer modified by sectioning or a record of chain alignment in the silicone, its orientation shows that the silicone next to the bonded interface was in a different mechanical state from the bulk after ageing, consistent with an interface that carries stress without failing. Sectioning unaged and unbonded silicone in the same way would distinguish these explanations.

## 1. Introduction

Chip-scale neural implants increasingly rely on CMOS integrated circuits that are too small for conventional hermetic enclosures, so the circuits must be protected by a conformal coating applied directly to the die [1, 2]. Silicone rubber is an attractive coating: it is biostable, compliant and has a long record in implants. It is, however, highly permeable to water vapour, so it cannot protect a circuit as a barrier. It protects instead by staying bonded to the surface: as long as there is no void at the interface, water that diffuses through the silicone cannot condense into a liquid film in which ions can move and corrosion can occur [1, 3].

Silicone-encapsulated test structures and CMOS circuits have remained electrically stable for years of accelerated ageing in saline [4–6]. In a companion paper we measured the underwater sheet resistance of the silicone–passivation interface directly, using aluminium combs in contact with the silicone, and found it to be of the order of 10^14^ Ω/□ after one year at 67 °C, with no insulation failure in 41 devices [7]. These electrical results imply an interface that stays bonded and dry, but they do not show what the bonded silicone looks like.

Cross-sections of encapsulated devices are usually examined for voids and delamination, not for the structure of the polymer itself. Mechanical sectioning smears a soft elastomer against hard inorganic layers, which makes the interface difficult to image. Here we report a cross-section of one silicone-encapsulated comb on silicon nitride after 300 days of accelerated ageing, prepared by a low-energy plasma sectioning process that cuts the elastomer and the inorganic layers together. We describe the integrity of the interface and a periodic pattern on the silicone section face whose orientation changes with distance from the substrate, and we discuss what this pattern can and cannot tell us about the bonded silicone.

## 2. Methods

### 2.1. Test structure and encapsulation

The sample was an interdigitated comb (IDC) of the type described in the companion paper [7] and in the first author’s thesis [8], made alongside its silicon nitride devices (batch FC). A 100 mm p-type <100> silicon wafer carrying 1 µm of wet thermal oxide was coated with 1 µm of SiN_x_ by low-frequency (380 kHz) plasma-enhanced chemical vapour deposition, and aluminium combs (nominal thickness 200 nm) were sputtered and patterned by lift-off. The die was cleaned ultrasonically in acetone, isopropanol and deionised water, rinsed until the rinse water exceeded 15 MΩ cm, dried at 150 °C for 10 min and activated in an air plasma for 10 min. It was then encapsulated in MED-6015 (NuSil; Part A to Part B 10:1 by mass), injected into a PTFE mould and degassed in a vacuum centrifuge [9] before curing at 150 °C for 30 min.

### 2.2. Accelerated ageing

The sample was immersed in phosphate-buffered saline at 67 °C in the accelerated life-testing apparatus (ALTA) [10], in the same bath as the batch FC cohort of the companion paper [7], but it was not one of that cohort: it was made for destructive analysis after ageing. Its impedance, measured in the same way as the cohort, remained stable throughout. After 300 days it was removed for sectioning.

### 2.3. Cross-sectioning and imaging

The encapsulated die was sectioned across the comb fingers (figure 1(a)) by MCS Ltd (UK) using their Perfect Edge process, in which a low-energy argon plasma exposes a cross-section through soft and hard layers together without mechanical contact. We have used this process before to examine voids in Parylene-C encapsulation [11]. The uncoated section was first imaged in a Zeiss Gemini 450 field-emission scanning electron microscope (SEM) with the backscattered-electron detectors (3.5– 5.5 kV, 5,000–50,000×). It was then coated with about 3 nm of chromium and imaged with the secondary-electron (SE2) detector at 3.5 kV and 4.4 mm working distance, at magnifications from 1,000× to 20,000×.

**Figure 1.**
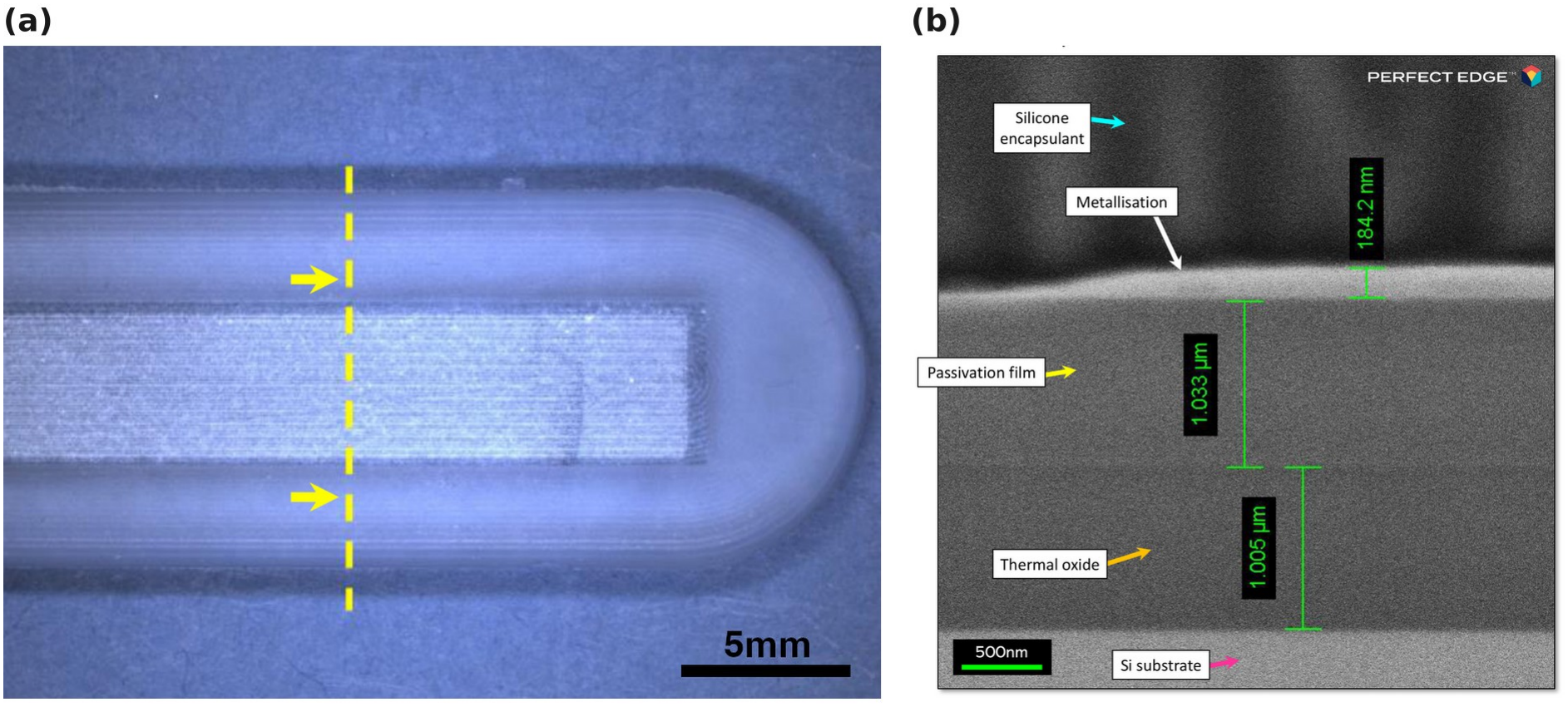
(a) The encapsulated comb (top view) with the position and direction of the cross-section (dashed line and arrows). (b) SEM cross-section at 20,000×, showing the silicone encapsulant, the aluminium metallisation (184 nm), the SiN_x_ passivation (1.03 µm), the thermal oxide (1.01 µm) and the silicon substrate.

### 2.4. Image analysis

The period of the pattern on the silicone section face was measured from the SEM images, calibrated by each image’s scale bar. For regions with bands in one direction, the intensity along each image row (or column) was mean-subtracted, windowed and Fourier transformed, the power spectra were averaged (with zero-padding to refine the peak position), and the period was taken at the spectral peak. For the labyrinthine pattern the two-dimensional power spectrum was averaged over angle.

### 2.5. Chain length of the silicone

The weight-average molecular weights of MED-6015 Part A (vinyl-functional base polymer) and Part B (hydride-functional crosslinker) were estimated from the viscosities on the supplier’s data sheet (5,500 and 95 mPa s) using the viscosity–chain-length relationship for polydimethylsiloxane of Dvornic *et al* [12], neglecting the effect of the functional groups. Contour lengths were calculated from the number of backbone bonds.

## 3. Results

### 3.1. Integrity of the interface

The layer stack was clearly resolved (figure 1(b)). The passivation and thermal oxide measured 1.03 and 1.01 µm and the aluminium 184 nm. Before ageing, the silicon nitride wafers alongside which the sample was made measured 1.04 µm of passivation and 209–210 nm of aluminium by profilometry [7]. The silicone was in continuous contact with the aluminium and with the passivation between the fingers across the whole section, with no delamination, voids, cracks or corrosion products at the interface (figures 1(b) and 2).

### 3.2. Periodic pattern on the silicone section face

The silicone section face was not uniform. It carried a periodic pattern of bands, visible at all magnifications from 1,000× upwards (figures 2 and 3). Next to the substrate the bands were straight, parallel and perpendicular to the interface (figure 2, box A, and figure 2(b)). Further from the substrate they became less regular (figure 2, box B), and in the bulk of the encapsulant they formed labyrinthine and herringbone-like patterns with sharp boundaries between regions of different orientation (figure 3(b)). In one region, a strip about 4 µm wide with bands running parallel to the interface lay between two regions in which they ran perpendicular to it (figure 3(a)). A shallow groove running up from the interface was also present (figure 2).

**Figure 2.**
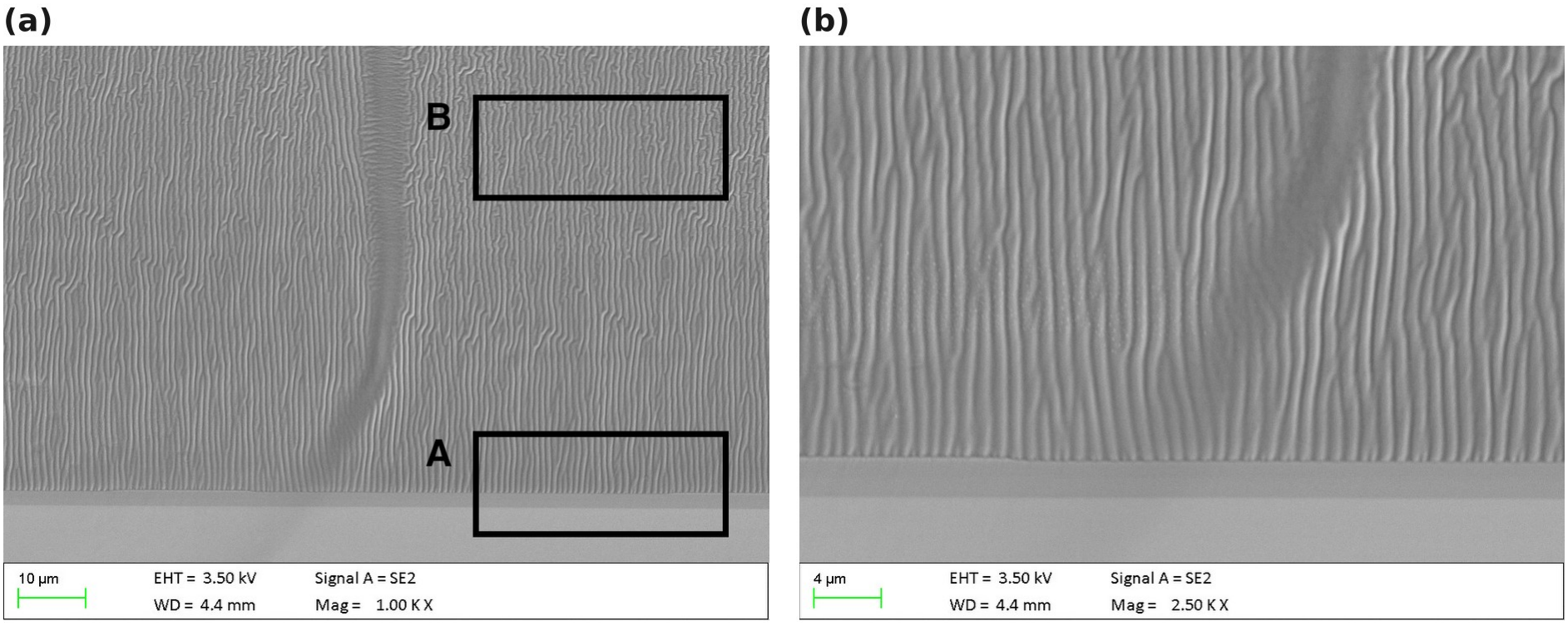
The silicone section face near the interface. (a) At 1,000×, with the substrate at the bottom: bands next to the interface (box A) are straight and perpendicular to it; further away (box B) they are less regular. A shallow groove runs up from the interface. (b) At 2,500×, next to the interface; the aluminium is just visible at the left.

**Figure 3.**
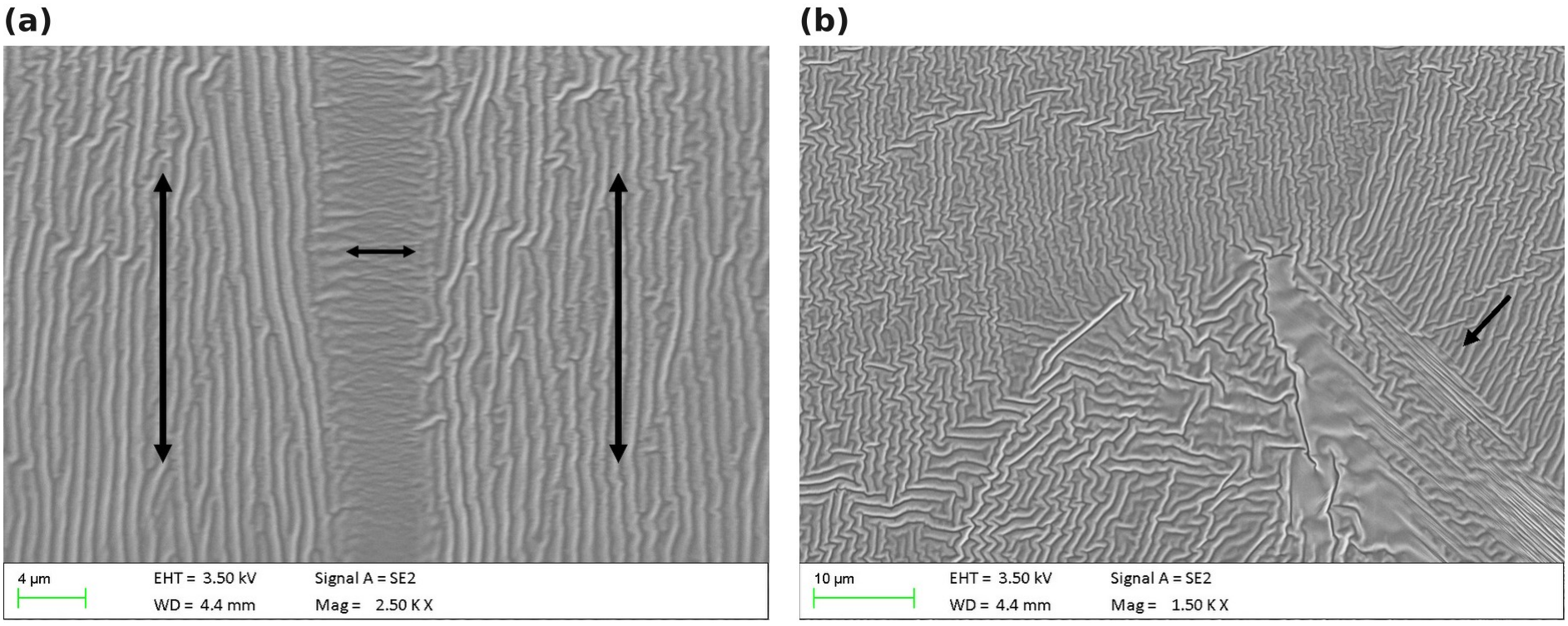
The silicone section face in the bulk of the encapsulant. (a) At 2,500×: a strip about 4 µm wide with bands parallel to the interface (short arrow) between regions with bands perpendicular to it (long arrows). (b) At 1,500×: labyrinthine and herringbone-like patterns with sharp boundaries between domains; the arrow marks curtaining from the sectioning process.

The pattern was already present before the section was coated. In backscattered-electron images of the uncoated section (figure 4), bands perpendicular to the interface rose from the silicone–metal boundary, with a period of 0.98–1.01 µm. After coating, the period was 0.83–0.94 µm next to the interface, further from it, in both orientations of figure 3(a) and in the labyrinthine bulk pattern of figure 3(b) (table 1). Position therefore changed the orientation and regularity of the pattern, but not its period.

**Table 1.** Period of the periodic pattern on the silicone section face (peak of the Fourier power spectrum). SE2, secondary electrons after chromium coating; BSE, backscattered electrons before coating.

| **Region (detector)** | **Figure** | **Band direction** | **Period (µm)** |
|---|---|---|---|
| Next to the interface (BSE, uncoated) | 4(a) | Perpendicular to interface | 0.98 |
| Next to the interface (BSE, uncoated) | 4(b) | Perpendicular to interface | 1.01 |
| Next to the interface, box A (SE2) | 2(a) | Perpendicular to interface | 0.83 |
| Further from the interface, box B (SE2) | 2(a) | Mostly perpendicular, less regular | 0.89 |
| Next to the interface (SE2) | 2(b) | Perpendicular to interface | 0.94 |
| Strip between two regions (SE2) | 3(a) | Parallel to interface | 0.94 |
| Regions either side of the strip (SE2) | 3(a) | Perpendicular to interface | 0.90, 0.93 |
| Bulk (SE2) | 3(b) | Labyrinthine (angular average) | 0.92 |

**Figure 4.**
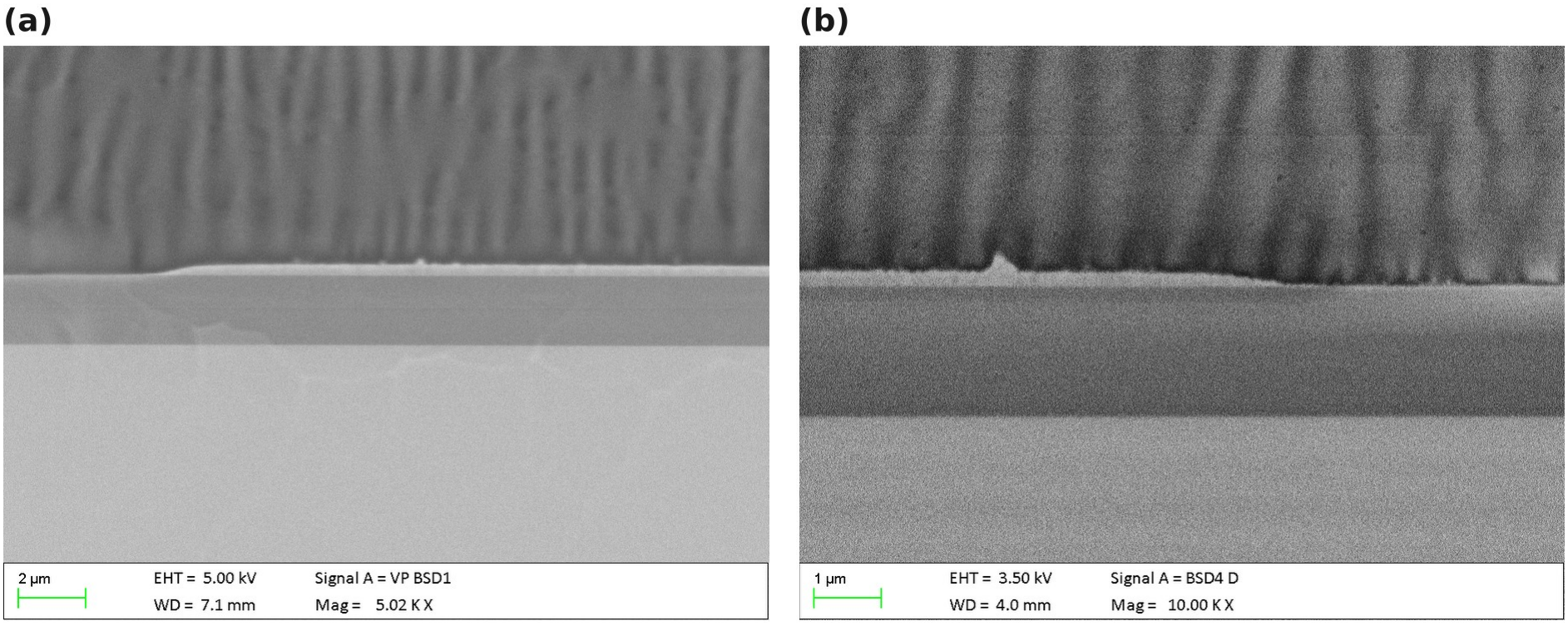
The uncoated section imaged with backscattered electrons, with the substrate at the bottom. (a) At 5,000× (5 kV); (b) at 10,000× (3.5 kV). Bands perpendicular to the interface are present before the chromium coating, with a period of about 1.0 µm.

### 3.3. Chain length of the silicone

The viscosities gave weight-average molecular weights of about 59 kDa for Part A and 7 kDa for Part B, corresponding to about 1,590 and 190 backbone bonds and contour lengths of about 260 and 32 nm.

## 4. Discussion

### 4.1. The interface after ageing

After 300 days in saline at 67 °C the silicone was still in continuous contact with the aluminium and the nitride. This agrees with the high and stable interfacial sheet resistance measured on the cohort aged in the same bath [7], and with the absence of a liquid water film that such a resistance implies. The passivation agreed with the wafer measurement to within 1%, but the aluminium was about 25 nm (12%) thinner. This may reflect variation across the wafer, or aluminium converted to oxide during ageing, which the companion paper considers as a possible contribution to the slow impedance changes [7]. A single section cannot separate these.

### 4.2. What the periodic pattern may represent

#### Two kinds of explanation are possible, and one sample cannot decide between them

The first is that the pattern formed on the section face during or after sectioning. Exposing polydimethylsiloxane to ions or plasma converts a thin surface layer into a stiff, silica-like skin; mismatch strain between this skin and the soft polymer underneath then buckles it into wrinkles [13–16]. Wrinkles with submicrometre to micrometre periods, in straight, herringbone and labyrinthine forms, have been produced on polydimethylsiloxane with a focused ion beam [13], and thin metal films on the polymer wrinkle in the same way [14]. The chromium coating cannot be the cause here, because the bands were present before it was applied (figure 4), but a skin formed by the argon plasma during sectioning remains possible. The wrinkle period depends on the thickness of the skin and on the ratio of its stiffness to that of the polymer underneath (the period scales as the skin thickness multiplied by the cube root of this modulus ratio) [16], so a uniform period, as found here, is what a uniform skin on a uniform silicone would produce. The orientation of wrinkles, on the other hand, follows the local stress: they align perpendicular to edges and steps where the stress is uniaxial, and form labyrinths where it is equal in all directions [14, 17]. The patterns seen by Lacour *et al* in gold films on silicone are of this kind [18].

The second is that the pattern reflects structure in the silicone that existed before sectioning, such as regions in which the polymer chains are aligned. Stretched silicone rubber shows orientation and, at low temperature, crystallinity [19], and the sharp boundaries between domains of orthogonal orientation in figure 3 resemble grains more than the gradual transitions usually seen in wrinkle patterns. The bands were also visible with backscattered electrons, whose signal depends on local composition and density as well as on topography, although topography alone can produce such contrast. The period of the pattern (about 0.9 µm) is of the same order of magnitude as the estimated contour length of the Part A chains (about 0.26 µm). With one sample, we cannot say whether this is more than a coincidence.

Both explanations lead to the same conclusion about the interface. Whether the orientation of the pattern records the stress in the surface layer at the time of sectioning or the alignment of chains in the silicone, it was set by the silicone, and it changed systematically with distance from the bonded substrate: uniaxial and perpendicular to the interface near it, isotropic or in domains further away. The silicone next to the interface was therefore in a different mechanical state from the bulk after 300 days of ageing. This is what would be expected if the silicone is strongly bonded to a rigid substrate and constrained by it, for example while it shrank during cure and cooled from 150 °C with a thermal expansion coefficient two orders of magnitude larger than that of silicon. That this constrained layer remained attached, rather than relieving its stress by delaminating, is consistent with the strong, hydrolytically stable adhesion that the electrical results require [7].

### 4.3. Limitations and next steps

This Note reports one sample, sectioned once, after ageing only; there is no section of an unaged sample, and no chemical or structural analysis of the surface layer. The images before and after coating rule out the chromium film as a cause, but not the sectioning itself. The groove in figure 2 and the curtaining in figure 3(b) show that the sectioning process leaves its own marks. The next step is to section, in the same way, an unaged sample, an aged sample and a free block of the same silicone that was never bonded to a substrate. Wrinkling caused by sectioning should appear on all three, with the same period, and its orientation near the interface should depend on bonding; structure present before sectioning should not depend on the ion dose and should also be visible in sections made without ions, for example by cryo-fracture. Atomic force microscopy of the pattern and polarised Raman spectroscopy or X-ray scattering of the near-interface silicone could then test for chain alignment directly.

## 5. Conclusions

After 300 days in saline at 67 °C, MED-6015 silicone remained fully bonded to aluminium and silicon nitride, with no delamination, voids or corrosion. Its section face carried a periodic pattern of bands, present before coating, with a period of about 0.9 µm throughout, whose orientation changed from perpendicular to the interface near the substrate to labyrinthine domains in the bulk. Whether this pattern is a sectioning artefact or a record of chain alignment, its orientation shows that the bonded silicone near the interface is mechanically distinct from the bulk. Sections of unaged and unbonded silicone made in the same way will show which explanation is correct, and whether the near-interface structure is a property of the bond that protects the circuit.

## Data availability statement

The SEM images are available from the corresponding author on reasonable request. The electrical data of the cohort aged alongside this sample are openly available at https://doi.org/10.82186/ssaph-3v123.

## Acknowledgements

A.S.I.’s PhD, from which this work came, was funded by the General Sir John Monash Foundation. This work was also supported in part by the CANDO project (Wellcome Trust 102037/Z/13/Z; EPSRC NS/A000026/1). We thank MCS Ltd for the cross-sectioning and SEM imaging.

